# Performance is not function: Quantifying functional capacity as divergence from an optimal null agent

**DOI:** 10.64898/2026.12.09.772557

**Authors:** Yogev Koren, Asaf Cohen, Adi Tayer Yeshurun, Jean-Jacques Orban de Xivry, Lior Shmuelof

## Abstract

Behavioral tasks are widely used to estimate sensory, motor, and cognitive capacities, but task performance is not identical to the function it is intended to measure. We illustrate this problem using a two-dimensional proprioceptive position-matching task. We first define a proprioceptive null agent and use it to predict performance. We show that matching errors depend on both agent-related and task-related factors, neither of which necessarily reflects proprioceptive capacity, and that scores based on summary statistics of errors can therefore be distorted. We then generalize this null-agent framework to other functions and domains by defining a counterfactual agent with zero capacity for the specific function of interest. To address these issues in multidimensional tasks, we introduce the multidimensional Guess Index (mGI), which expresses performance relative to the null agent’s predicted performance and addresses geometric and statistical limitations of Euclidean- and Mahalanobis-based multidimensional aggregation. Across three datasets, we confirm that factors affecting aggregation are present and that different aggregation approaches and scales produce substantially different individual rankings, indicating that they quantify related but distinct properties. We also show enhanced discrimination of selected experimental factors by the mGIs. Future work should evaluate the framework in additional behavioral domains and examine the properties of alternative formulations.

## Introduction

Behavioral tasks are often used to estimate neural and functional capacities. In cognitive, clinical, and sensorimotor neuroscience, task-performance scores are used to compare experimental conditions or cohorts and to identify impairments or deficits. In these settings, raw performance scores are often difficult to interpret in isolation; their meaning depends on how they compare with a reference condition, cohort, or other explicit benchmark.

Even in rigorously designed tasks, performance is generated by the interaction between the functional capacity of interest and irrelevant factors, such as stimulus distributions, workspace geometry, coordinate systems, response strategies, biomechanical constraints, and measurement noise. These factors can cause conventional performance metrics to conflate variance related to the function of interest with variance introduced by the task and measurement process.

For example, the joint-angle matching task is often used to assess the acuity of the sense of joint position, a submodality of proprioception [1]. In a typical task, a joint is passively positioned, and the blindfolded participant reports its perceived position. Repeated testing across joint angles generates matching errors, defined as the reported angle minus the tested angle [2]. These errors are commonly summarized using the mean signed error, mean absolute error, and error variability, which are then used as measures of task performance.

In a recent report, Koren et al. [3] critically evaluated these standard task performance metrics, using a construct termed the Sensible Senseless Person (SSP). The SSP is an ideal observer [4], with zero capacity for task-relevant sensory information, and therefore cannot condition its response on the current joint-angle target. Under squared-error loss, its optimal response is a constant equal to the expected target value under the information available to it. When the target distribution is unknown, the agent relies on its own prior distribution. This strategy causes errors in the joint-angle matching task to vary systematically with target positions (see Figure 1).

**Figure 1.**
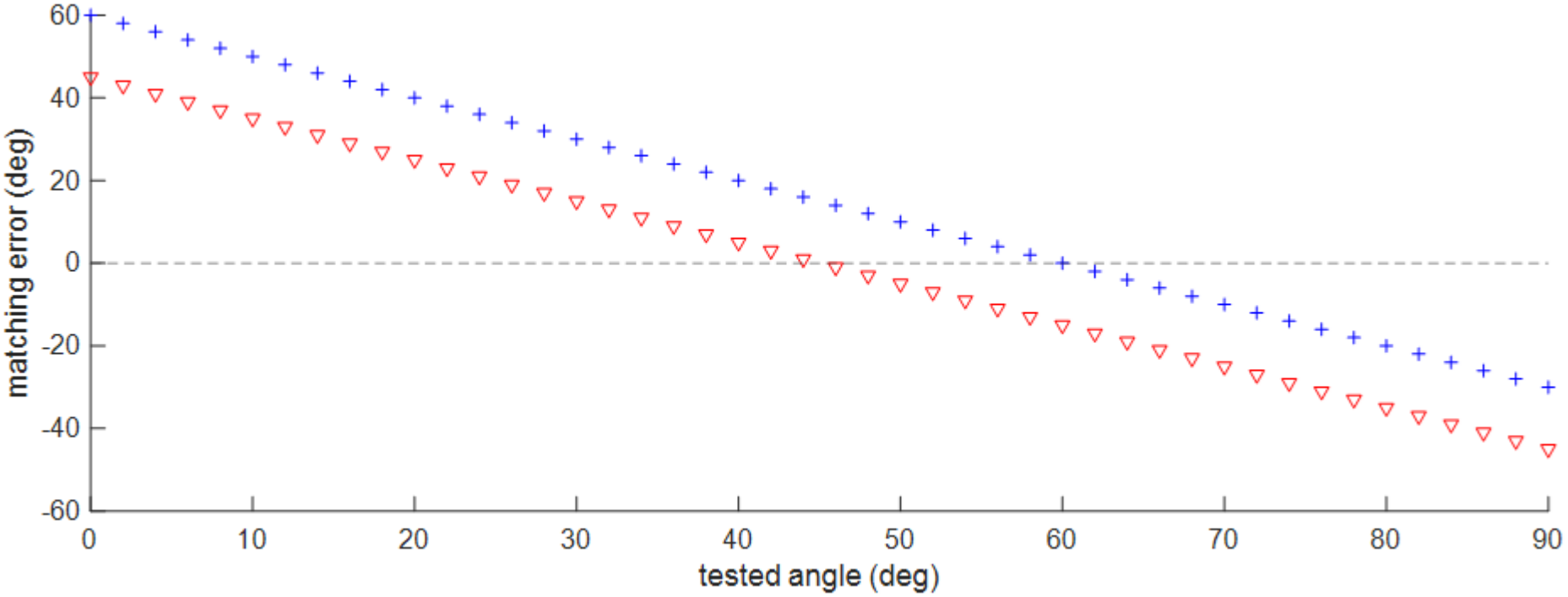
Graphical representation of the expected error pattern of 2 null agents tested along a 0-90 degrees range of angles. The red agent consistently reports 45, which is the mean of all tested angles, and the blue agent consistently reports 60 degrees. For both agents a linear relationship between errors and test angles is observed, with a slope equal to -1. The difference in reported values simply causes the entire curve to translate vertically. Importantly, if the same 2 agents were tested along a different range of angles, a different range of errors would be observed, and any summary statistics based on these errors would change.

The mechanism is straightforward. An agent that produces the same response on every trial generates different errors when tested at different positions. Likewise, changing the agent’s constant response or changing the distribution of tested positions alters the resulting error pattern. Consequently, matching errors can depend strongly on the spatial arrangement of test targets and on the agent’s prior distribution. Neither factor necessarily reflects sensory acuity, yet both can influence standard performance measures. Applying the SSP framework to joint position-matching led to the Guess Index (*GI*), which quantifies the divergence of an individual’s performance from the performance predicted for the null agent tested under the same set of targets and prior distribution. Thus, the *GI* ensures that individuals are evaluated against a case-sensitive null agent, anchoring a guess level performance at 1.

The use of an optimal null agent as a benchmark is well established in psychophysics and decision theory. For example, binary (2 alternatives) forced-choice paradigms routinely account for the performance expected from strategic responding under the task’s alternative structure [5]. These follow similar principles of a simple coin-tossing task, where the agent consistently reports a single value (heads or tails) on every trial. In such cases, the success or error rates are determined based on the actual distribution of values. For example, if heads and tails occur with equal probability, the agent’s success rate is 50%. If, by chance, heads occurs with probability 0.60, the agent’s success rate depends on the value it chooses to report; 60% for heads and 40% for tails. The contribution of the SSP and *GI* framework was the application of this logic to continuous, non-probabilistic position-matching tasks, in which the null prediction depends on the spatial distribution of targets and the geometry of the response space.

Here, we retain the idea that behavioral performance can be scaled relative to a function-specific null agent, or an SSP analogue, and generalize this framework by demonstrating how such an agent can be flexibly defined for different functional capacities and tasks. A null agent is a counterfactual agent with zero capacity for the specific function or trait being tested, while retaining abilities and information outside the scope of that function. The null agent is not intended to represent a clinical phenotype. Rather, it defines the performance expected when the targeted capacity is absent under the rules of the task. This definition allows null agents to be specified for different capacities, tasks and for different research questions within the same task.

Importantly, multidimensional tasks in the sensory and motor domains are common, including end-effector position matching, reaching, stepping, locomotor adaptation, and clinical motor assessment [6-9]. In such tasks, errors may be expressed in coordinate systems with different units and may exhibit unequal magnitudes, variances, and covariances across dimensions. These properties complicate the aggregation of multidimensional performance into a single score. We therefore introduce a multidimensional implementation of the framework, the multidimensional Guess Index (*mGI*).

The aim of this report is therefore to demonstrate how the proposed framework can be flexibly implemented in multidimensional sensory and motor tasks, and to evaluate the *mGI* against conventional scoring systems and multidimensional aggregation approaches; Euclidean and population-based Mahalanobis distances. The *mGI* is one possible implementation of this framework; alternative formulations may be preferable when the loss function, null agent, covariance structure, coordinate system, or inferential objective differs.

## Theoretical framework

### The SSP as a proprioceptive null agent

Ideal observer models propose that sensory signals are combined with prior probability distributions [10], with the relative contribution of each source determined by its reliability [11]. The resulting percept or estimate is then used to guide a response according to a specified decision rule. Within this framework, when task-relevant proprioceptive input is absent, the agent’s estimate of joint position is determined entirely by its prior distribution. Under squared-error loss, the agent chooses the reporting strategy that minimizes the expected sum of squared deviations between reported and tested positions. Let *r_i_* and *t_i_* denote the reported and tested positions on trial *i*, respectively. The loss function is therefore:

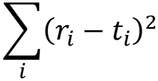

The loss is minimized when the agent reports the expected target value:

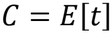

where *C* is a constant and *E*[*t*] denotes the mean of the target distribution. This is the theoretical optimum when the target distribution is known. In practice, the distribution may not be known to the agent. The agent must therefore rely on its own prior, which represents its information about likely target values. The optimal strategy is consequently to report a single constant value equal to the mean of that prior. Put simply, the optimal strategy of the agent is to consistently report a single value, equal to the mean of its prior distribution.

*For formal mathematical proof, see Supplementary Materials.

### How test structure and priors affect errors

In common practice, an error is the deviation of an observed response from perfect performance. In position matching, we define error as response minus target:

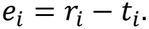

The consequences of a constant-response strategy are easiest to see in one dimension. Suppose a joint is tested at every integer angle from 0° to 90°, and an observer with no access to the current target position always reports 45°. The observer makes the same response on every trial, but the errors differ because the tested positions differ: +45, +44, +43…-44, −45°. Thus, error varies linearly with target position, with a slope of −1 (Figure 1). If the same observer always reports 60°, the errors become +60, +59, +58…-29, −30°, but the linear relationship and the -1 slope are maintained. In both cases, the observer is equally devoid of target-specific sensory information, yet task performance, as quantified by the mean signed error and mean absolute error, differ between them. Changing the tested range has a similar effect, but it also changes the error variance, which is another common task performance metric.

*For formal mathematical proof, see Supplementary Materials.

### Target structure and priors in two dimensions

The same issue arises in two dimensions. Imagine a test for an end-effector position on a plane, with targets distributed around three circles centered at the origin. One observer (proprioceptive null agent) always reports [0, 0], whereas another always reports [3, 4]. Both produce one response regardless of the target. The two observers therefore generate error clouds with different locations, although neither uses target-specific information (see Figure 2, panel a).

**Figure 2.**
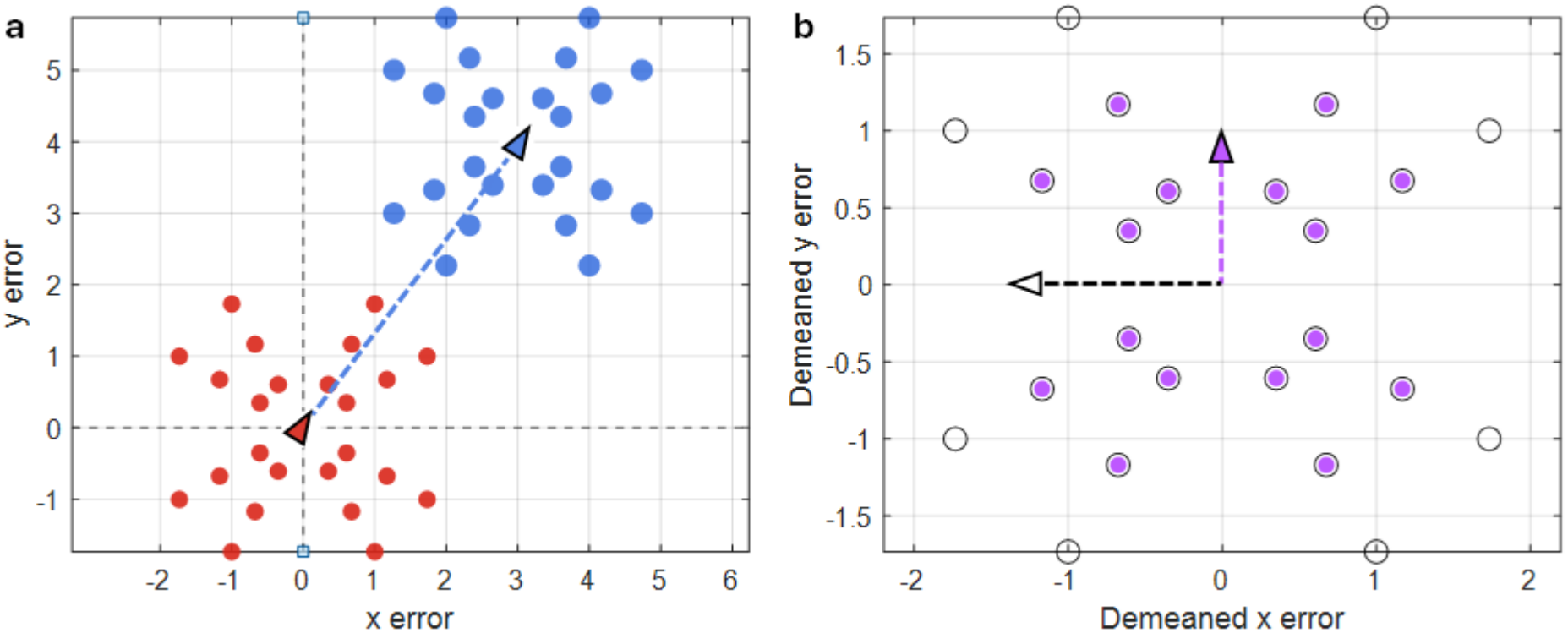
Graphical representation of the expected error patterns of 2 null agents tested on the same set of target positions, uniformly distributed around the position [0,0]: the red agent always reports the position [0,0], whereas the blue agent [3,4]. In panel **a**, the expected pattern of errors. For signed errors, both the dimensional mean (arrowhead position) and the Euclidean distance (arrow length) differ across agents; these same differences are present for absolute errors (not shown). In Panel **b**, errors were demeaned to isolate their variance, thereby eliminating any spatial bias. Following this centering, both agents exhibit an identical spatial pattern of errors, and their mean Euclidean distances are equivalent (black arrow). However, the mean planar distance from the origin, represented by arrow length, differs depending on whether the agents are tested on the full set of targets (black circles and black arrow) or only a subset (purple dots and purple arrow). This distance is a two-dimensional Euclidean estimate of the variance of the errors. This example emphasizes that common performance scales remain sensitive to task factors entirely unrelated to sensory function. * In panel **b**, arrow directions are arbitrary, whereas arrow lengths estimate the mean planar distance (magnitude), which is the two-dimensional Euclidean estimate of error variance.

For the observer reporting [0, 0], the error vectors point from each target toward the origin. For the observer reporting [3, 4], the entire error pattern is translated by [3, 4]. Thus, their mean signed-error vectors and mean absolute-error vectors differ, as do their Euclidean magnitudes when these vectors are used as multidimensional summaries. If errors are centered around their respective means, their trial-to-trial dispersion becomes identical under the same target set. Restricting the task to a subset of targets changes that dispersion, even though the observers’ capacities and response strategies are unchanged (Figure 2, panel b).

This example also highlights the role of coordinate representation. A planar error can be summarized in Cartesian coordinates using Euclidean distance, but a polar representation uses radial and angular components with different units and covariance. While polar coordinates could be transformed to Cartesian coordinates, a researcher’s convenience should not, in principle, dictate the coordinate frame used.

### The *GI* and the *mGI*

To implement this framework in the joint position-matching task, Koren et al. proposed the Guess Index (*GI)* [3]. The *GI* expresses an individual’s performance relative to the expected performance of the null agent (SSP) under the same test structure and prior.

Specifically:

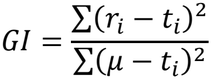

Where *r_i_* and *t_i_* are the reported and tested values in the *i*-th trial, and *μ* is the mean of the prior distribution. Because the agent’s internal prior is not directly observable, its mean was empirically estimated as the mean of all reported values.

In higher-dimensional tasks, one option is to compute a one-dimensional score separately for each coordinate and then aggregate the resulting scores. Common aggregation methods include Euclidean distance and population-based Mahalanobis distance. Euclidean aggregation is a geometric combination of orthogonal components:

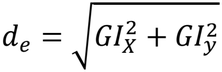

This aggregation is sensitive to differences in magnitude and variance between dimensions and to the covariance structure among dimensions. Mahalanobis distance [12] addresses scale, variance and covariance by expressing deviations in standardized units and incorporating the covariance structure of the measured dimensions:

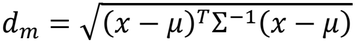

where *d_M_* is the Mahalanobis distance, *x* is the vector of dimension-specific *GI* scores, and *μ* and *Σ* are the mean vector and covariance matrix estimated from a reference population.

Mahalanobis distance, however, is direction-insensitive (see Figure S2), which is problematic when the aggregated scores are directional (when small and large values equally far from the mean have different meaning; good and bad performance). An uncentered Mahalanobis distance, in which the population mean, *μ*, is not subtracted from the score vector, provides a partial solution, but is sensitivity to differences in ratio of the mean to the standard deviation (μ/σ) across dimensions.

The vulnerabilities of the Euclidean and Mahalanobis based approaches are explained in detail in the Supplementary Materials. To address these vulnerabilities, we apply a Mahalanobis-type quadratic form directly to trial-level errors rather than to dimension-specific *GI* scores.

Specifically:

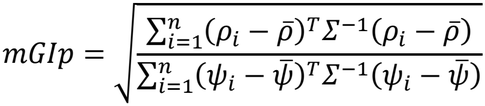

Where, *ρ_i_* and *ψ_i_* denote the observed (real) and predicted error vectors, respectively, on trial *i*; *ρ̅* and *ψ̅* denote their respective mean vectors; and *Σ* denotes the error covariance matrix. Thus, expressed as a ratio of Mahalanobis distances, the *mGIp* quantifies error variance while controlling for anisotropic scale and variance, and covariance across dimension. At the same time, it preserves the intuitive interpretation and anchor value of the original one-dimensional index.

According to ISO 5725-1:2023, measurement *accuracy* has two components: *trueness* and *precision*. *Trueness* reflects closeness to the true value, whereas *precision* reflects the consistency of repeated measurements. The above *mGIp* closely relates to *precision*, as it reflects the ratio of observed and predicted variance of the errors. In error space, scale differences are reduced to systematic bias because positive and negative errors can cancel when averaged. This bias contributes to both the numerator and denominator, thereby reducing the influence of disproportionate dimensional contributions on the ratio. Therefore, a *trueness* variant of the *mGIp*, in which the mean vector *μ* is not subtracted from the error vector, is also reasonable. In fact, this later variant is consistent with the 1D *GI* formulation.

Specifically:

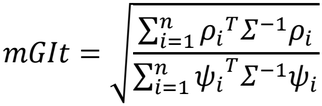

The above formulations are not restricted to a specific number of dimensions and can be extended to any number of dimensions. Importantly, in one dimension the covariance matrix *Σ* reduces to a scalar, namely the error variance. Because the same variance enters both the numerator and denominator, it cancels from their ratio (this simplification does not generally occur in higher dimensions). Consequently, in one dimension, the *mGIt* reduces to the square root of the *GI*.

The formulations above are not the only possible implementation (see an example in the Supplementary Materials). Alternative covariance estimators, coordinate systems, loss functions, and null-agent definitions may be preferable for different capacities or research questions. The *mGI*s should therefore be interpreted as one implementation of a broader null-agent framework.

### Empirical evaluation

To evaluate the proposed framework, we used 3 datasets: a previously reported two-dimensional sensory end-effector position-matching dataset from KU Leuven [7, 13-15], as well as two datasets from ongoing studies at Ben-Gurion University of the Negev, involving a two-dimensional stepping task and a three-dimensional reaching task. In each case, we began by defining the null agent or agents appropriate for the task and capacity of interest. Then, we evaluated the candidate scales using the same general framework. First, we examined whether axis-specific scores differed in magnitude or variability, were correlated across dimensions, or differed in their mean to standard deviation ratio (*μ/σ),* because any of these properties can affect multidimensional aggregation. Second, we estimated the concurrent validity of the different scales. To do so, we examined whether the different measures ranked individual observations similarly, using Spearman correlations and ranking-based limits of agreement [16]. Third, where clinically or experimentally expected effects were available, we compared the ability of the different scales to discriminate between groups or task conditions. For convenience, we always use the same loss function (squared error loss).

For consistency with ISO 5725-1:2023 terminology, candidate scales were classified as measures of *trueness* or *precision*, and evaluated separately. Table 1 summarizes the different scales and their abbreviations. Since standard deviation is both a performance scale and a statistical parameter, these are abbreviated as SD and StD, respectively.

**Table 1.** Categories, Scales and their abbreviations.

|  | Euclidian distances (suffix E) |  | Mahalanobis distances (suffix M) |  | mGIs |
|---|---|---|---|---|---|
| *trueness* | *MAE_E* | *GI_E* | *MAE_M* | *GI_M* | *mGIt* |
| *precision* | *SD_E* |  | *SD_M* |  | *mGIp* |

*Mean absolute error (MAE), standard deviation (SD), guess index (GI, 1-dimensional), and multidimensional guess index (mGI). The suffix E for Euclidian, the suffix M for Mahalanobis, indicating the multidimensional aggregation approach. The suffix **t** for trueness and the suffix **p** for precision. The GI has only a trueness variant because it reflects the original formulation, and, as shown above, the mGI can replace it.*

### Sensory position matching

Here we used data from 4 studies [7, 13-15], comprising the results of a 2-D contralateral position-matching task (see Methods for description). The task is designed to capture end-effector matching errors, which are used to infer the acuity of the sense of position. For each participant, the prior was estimated from the mean of all their reports (see below for an alternative estimate). In all cases, the dominant right hand served as the target hand, and the left as the matching hand. In all studies, younger and older adults were tested and compared. In 2 studies [7, 14], both hands served as the target and as the matching hand, allowing to evaluate any differences between the dominant and nondominant hands. The a-priory expectation was that older adults would perform worse than the younger adults, as indication to age-related decline in the acuity of the sense of position.

First, score magnitudes and variability along the different dimensions, and their correlations were evaluated, to explore possible vulnerabilities of the Euclidian distance approach. Specifically, large difference in magnitude or variability, as well as correlation of scores across dimensions, compromise aggregation of scores using Euclidian distance approach (see Supplementary Materials). Also, the ratio of the mean score to the StD of the score along the different dimensions was computed to explore vulnerabilities of the uncentered Mahalanobis distance approach, where large difference in ratios compromise multidimensional aggregation using this approach. A summary of these values appear in Table 2.

**Table 2.** Parameters that compromise multidimensional aggregation-sensory.

|  | ***x*** | ***y*** | ***Pearson R*** | ***μ/σ***<br>*[x, y]* |
|---|---|---|---|---|
| ***GI*** | 0.3 (0.3) | 0.1 (0.1) | 0.25 | [1.1, 1.3] |
| ***MAE*** | 4.5 (2.3) | 2.0 (0.9) | 0.12 | [2.0, 2.3] |
| ***SD*** | 3.5 (1.6) | 1.8 (0.6) | 0.49 | [2.3, 3.2] |

*Mean absolute error (MAE), standard deviation (SD), guess index (1-D GI), and mean to standard deviation ratio (μ/σ). Pearson R is the correlation coefficient between scores along the x and y axes.*

This analysis revealed that, in all cases, the mean and the StD of scores along the X-axis were much greater than those values along the Y-axis, and correlation between scores were low to moderate. In terms of mean to StD ratio, values ranged between 115-140% (e.g., for SD: 3.2/2.3=1.4, which is a 140% difference). Setting aside the inherent limitations of the MAE and SD, these results indicate that a Euclidian based score is unfavorable for all scales, while an uncentered Mahlanobis distance score might be reasonable for the GI and MAE scales.

Next, we evaluated the agreement and correlation between scales. Given that measurement units differ between scales, for agreement we used the difference in rank of participants in each scale, and expressed them as percentiles. For the limits of agreement, we used the range 2.5-97.5 of percentiles. For consistency, we also evaluated the monotonic association between scales based on ranks (I.e., Spearman correlation coefficient). Results of these analyses are presented in Table 3, and in Figure 3. Overall, while the observed correlation coefficients were all above 0.7, agreement between scales was generally poor and spanned many tenths of percentiles.

**Figure 3.**
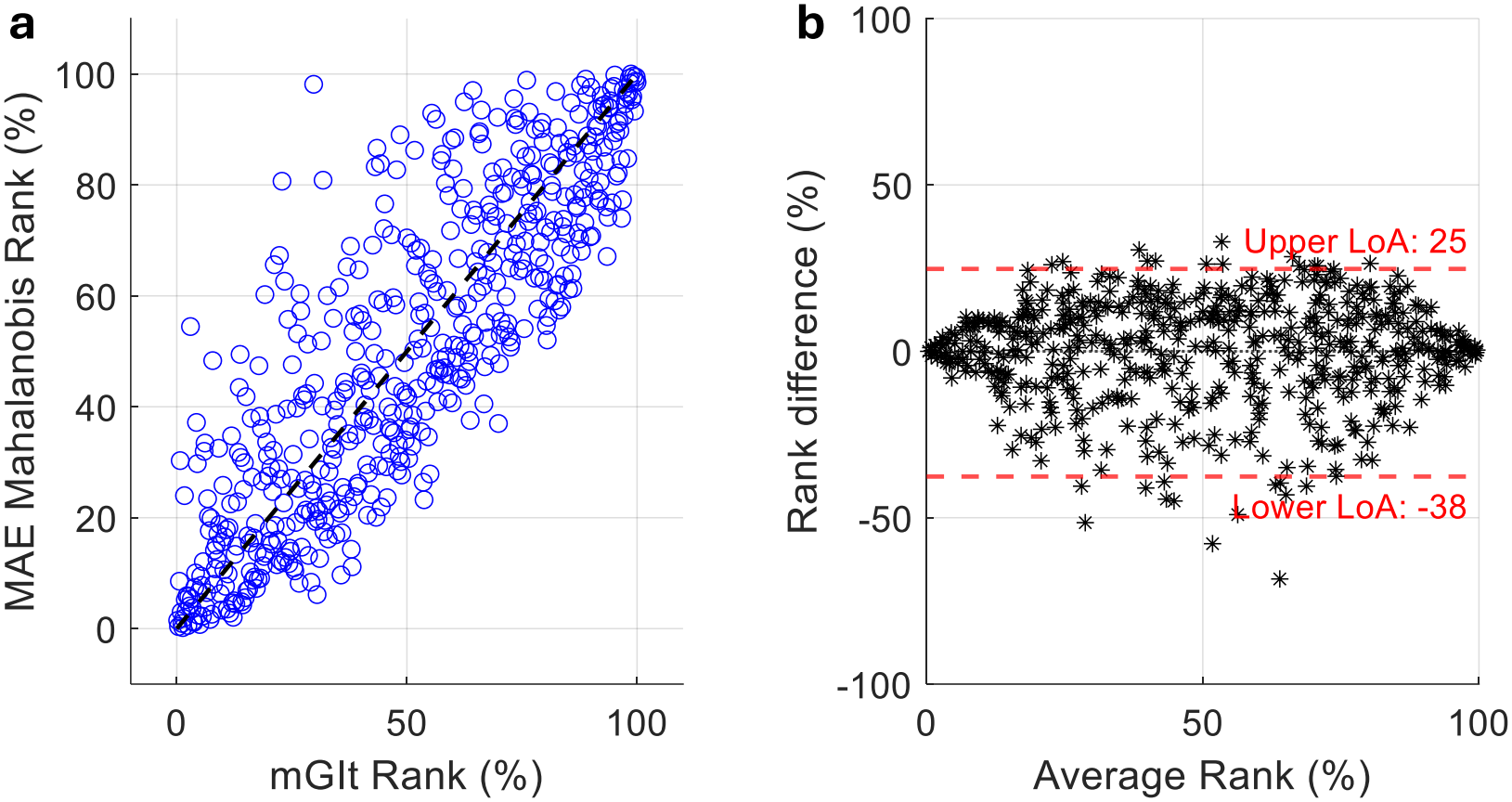
Agreement between rankings obtained with mGIt and GI_E in the sensory position-matching dataset. Left: percentile rank based on GI_E plotted against percentile rank based on mGIt. The diagonal identity line represents identical rankings. Right: difference between the two percentile ranks (mGIt rank – GI Euclidean rank) plotted against their average rank (Bland-Altman analysis). Dashed horizontal lines indicate the empirical 2.5th and 97.5th percentiles of the rank differences.

**Table 3.**
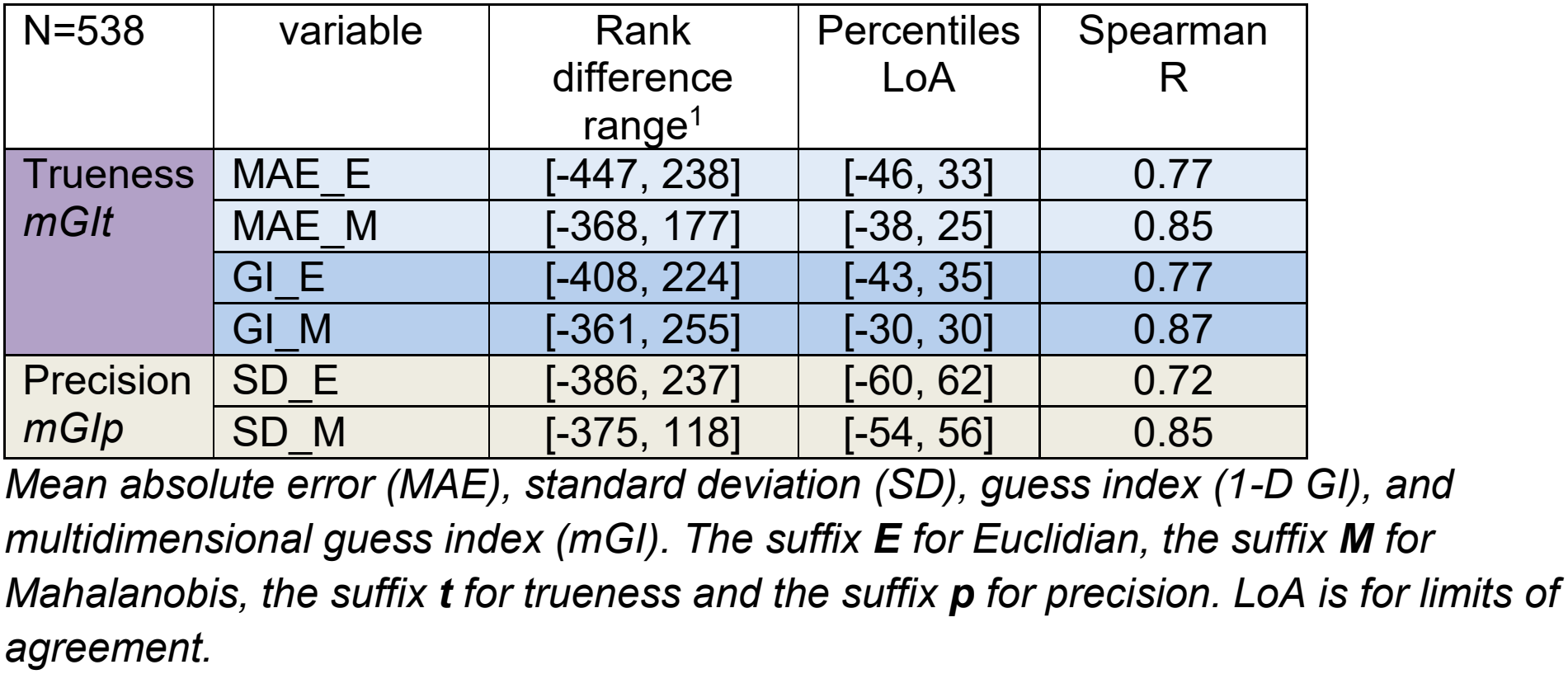
Correlation and agreement-sensory.

To evaluate differences between age groups, separate linear models were fitted for each outcome measure, with the score as the dependent variable and age group as a between-subject factor. To evaluate differences between target hands, mixed-effects models were fitted to data from studies in which both hands were tested, with ‘Subject’ included as a random intercept and ‘Hand’ as a within-subject fixed effect. Results of all these models appear in Table 4.

**Table 4.** Results of the models for the sensory test.

|  | Group (df=1,363) | R<sup>2</sup> | Hand (df=1,342) | R<sup>2</sup> |
|---|---|---|---|---|
| mGIt | F=16.8, p<0.001 | 0.04 | F=0.2, p=0.7 | 0.0 |
| mGIp | F=11.7, p=0.001 | 0.03 | F=5.6, p=0.02 | 0.01 |
| GI_M | F=18.5, p<0.001 | 0.05 | F=2.7, p=0.10 | 0.004 |
| MAE_M | F=18.0, p<0.001 | 0.05 | F=1.9, p=0.17 | 0.003 |
| SD_M | F=10.2, p<0.001 | 0.002 | F=4.4, p=0.04 | 0.007 |
| GIE | F=8.7, p=0.003 | 0.003 | F=1.5, p=0.23 | 0.002 |
| MAE_E | F=7.4, p=0.007 | 0.02 | F=1.8, p=0.19 | 0.003 |
| SD_E | F=9.4, p=0.002 | 0.03 | F=3.0, p=0.08 | 0.005 |

*For interpretability, models included a single factor: Group or Hand, each having 2 levels. R<sup>2</sup> for Hand models represent the pseudo-R<sup>2</sup> value. For all scales, the difference between age groups indicated worse performance of the older adults compared with the younger adults. Comparison between hands revealed a significant difference only for the mGIp and SD\_M models, both indicating that performance was worse when the dominant right hand served as the target compared to cases where the left hand served as the target.*

Briefly, all scales captured the difference between age groups, with older adults performing worse than younger adults. Yet, the effect of aging seems to be small, and explained 5% or less of the variance (R^2^<=0.05). That said, group discrimination in Euclidian based scales was slightly reduced compared with the other scales, and that discrimination was better captured by measures of *trueness* than measures of *precision* (based on test statistics and effect size).

Most models for hand dominance failed to capture a significant difference between hands, with R^2^<=0.01. Two models, however, reached a significance level (*mGIp* and SD_M, with p=0.02 and p=0.04, respectively), both belonging to scales reflecting *precision*, and both indicating that scores were lower (better performance) when the left hand served as the target. The last precision scale, SD_E, neared the significance level (p=0.08).

In the analysis above, *mGI*s were computed based on the original SSP, and priors were therefore estimated from the mean of all reported values. Given that in all studies, the starting position of each trial was the last reported position, we also estimated the priors as the mean of all relative reports. This has led to a negligible effect on Group discrimination, and slightly greater discrimination between hands for the *mGIp* (as indicated by test statistics: F_1,342_=9.5, p=0.002, for the alternative prior estimate).

### Motor position matching

#### Stepping

In a precise stepping study, persons with stroke (PwS) and healthy controls (HC) were asked to make 1 stride (2 steps) from a fixed starting position, and to precisely position the center of their forefoot on one of 3 targets (2-D task): a target positioned in front of the stepping leg at a distance equal to the participant’s preferred stride length, a target located at a distance 15% greater, and a target translated 15% medially to the first target. Both legs were tested on each target, while using or not using handlebars for balance support.

Precise stepping requires several interdependent capacities. Here, the capacity of interest was one’s ability to modulate its stride parameters to accommodate environmental demands, i.e., increase stride length or decrease stride width, to match the different target locations. Therefore, the null agent is completely deprived of this ability, i.e., a stereotypical person: a person who cannot modulate its stride parameters and consistently executes the same motor action. The parameters of this stereotypical stride were estimated from the mean of all reports (final position of the stepping leg).

The a-priory expectations were that PwS would perform worse than HC, and that using the handlebars would improve performance. Since stepping is a bipedal task, no a-priori assumptions were made with respect to the difference between the affected and unaffected leg among PwS.

First, we evaluated the parameters expected to affect the Euclidian and group-level Mahalanobis distances. Results of this analysis are presented in Table 5, showing that, across all scales, at least one of the following was observed: differences in magnitude between the two dimensions, differences in standard deviation, and/or correlations between scores. In some cases, more than one of these characteristics was present simultaneously. These observations indicate that Euclidian distance is an unfavorable aggregation approach. The mean to StD ratio also differed between dimensions for all scales, with this difference ranging from ∼140-200%, possibly indicating that a Mahalanobis distance-based approach is also unfavorable.

**Table 5.** Parameters that compromise multidimensional aggregation-stepping.

|  | ***x*** | ***y*** | ***Pearson R*** | ***µ/σ***<br>*[x,y,]* |
|---|---|---|---|---|
| ***GI*** | 0.11 (0.26) | 0.28 (0.37) | 0.77 | [0.4, 0.8] |
| ***MAE*** | 16.0 (12.6) | 37.7 (46.2) | 0.68 | [1.3, 0.8] |
| ***SD*** | 14.1 (16.0) | 22.7 (19.7) | 0.88 | [0.88, 1.2] |

*Mean absolute error (MAE), standard deviation (SD), guess index (1-D GI), and mean to standard deviation ratio (µ/σ). Pearson R is the correlation coefficient between scores along the x and y axes.*

Next, we evaluated the correlation and agreement between ranks based on the *mGI* scales and ranks based on Euclidian and Mahalanobis distances. This analysis appear in Table 6, showing that, despite well correlated ranks (excluding SD_M based ranks), agreement between scales was rather poor in all cases.

**Table 6.** Correlation and agreement-stepping.

| N=200 | variable | Rank difference range | Percentiles LoA | Spearman R |
|---|---|---|---|---|
| Trueness<br>*mGIt* | MAE_E | [-169, 154] | [-46, 61] | 0.61 |
|  | MAE_M | [-169, 156] | [-44, 51] | 0.65 |
|  | GI_E | [-173, 88] | [-39, 34] | 0.80 |
|  | GI_M | [-174, 98] | [-48, 41] | 0.70 |
| Precision<br>*mGIp* | SD_E | [-170, 165] | [-66, 70] | 0.61 |
|  | SD_M | [-174, 173] | [-76, 74] | 0.20 |

*Mean absolute error (MAE), standard deviation (SD), guess index (GI, 1-dimensional), and multidimensional guess index (mGI). The suffix E for Euclidian, the suffix M for Mahalanobis, the suffix **t** for trueness and the suffix **p** for precision. LoA is for limits of agreement.*

Finally, we evaluated the ability of the different scales to discriminate between factors levels. To do so, mixed-effects models were used, with ‘Subject’ as a random intercept, and the different scales as the predicted term. As fixed effects we included the term ‘Leg’ as a 3-level factor (healthy, non-paretic and paretic), ‘Support’ as a 2-level factor (with and without), and their interaction.

Results of all models appear in Table 7, showing that, *mGIt* and *mGIp* models were the only models showing significant effects of both Leg and Support, and that they had the highest R^2^ values among the scales examined (0.18 and 0.21, respectively). Furthermore, from among all scales capturing differences between legs, the *mGIp* was the only one to differentiate between the 3 types (see Figure 4). Specifically, it was the only scale for which post-hoc pair-wise comparisons revealed that performance of paretic legs was worse than that of non-paretic legs.

**Figure 4.**
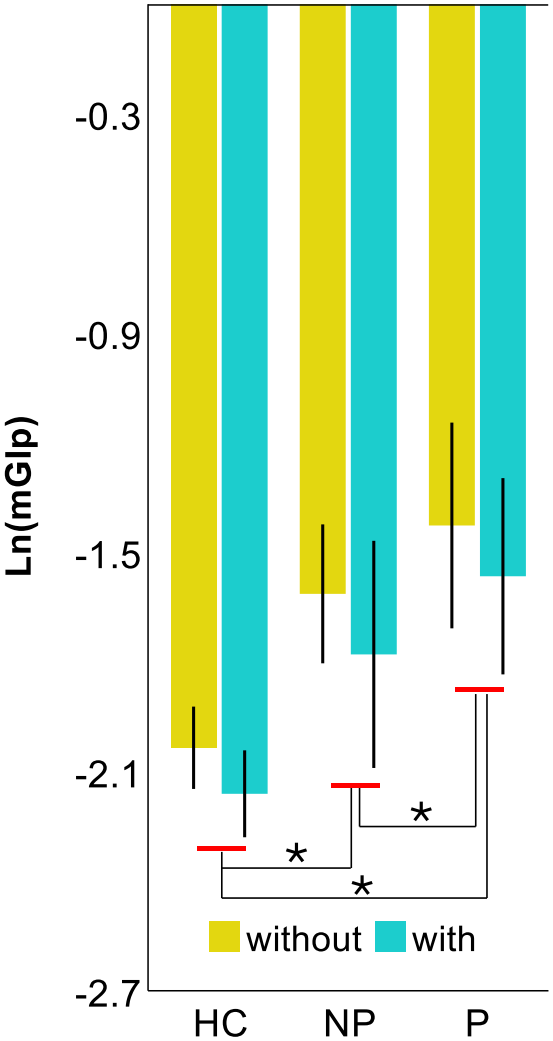
Comparison of performance across legs when using handrail support (turquoise) and when not using handrail support (orange). Across all leg types, handrail support was associated with better performance, reflected by lower mGIp scores, than the no-support condition. Paretic legs had higher scores, indicating worse performance, than both nonparetic and healthy legs, whereas nonparetic legs had higher scores than healthy legs. The interaction was not significant, indicating that these effects were consistent across support conditions. Values represent natural log-transformed mGIp scores. Healthy Controls (HC), Non-Paretic (NP), and Paretic (P). ‘*’ indicates a significant difference. Horizontal red bars are grouping elements.

**Table 7.**
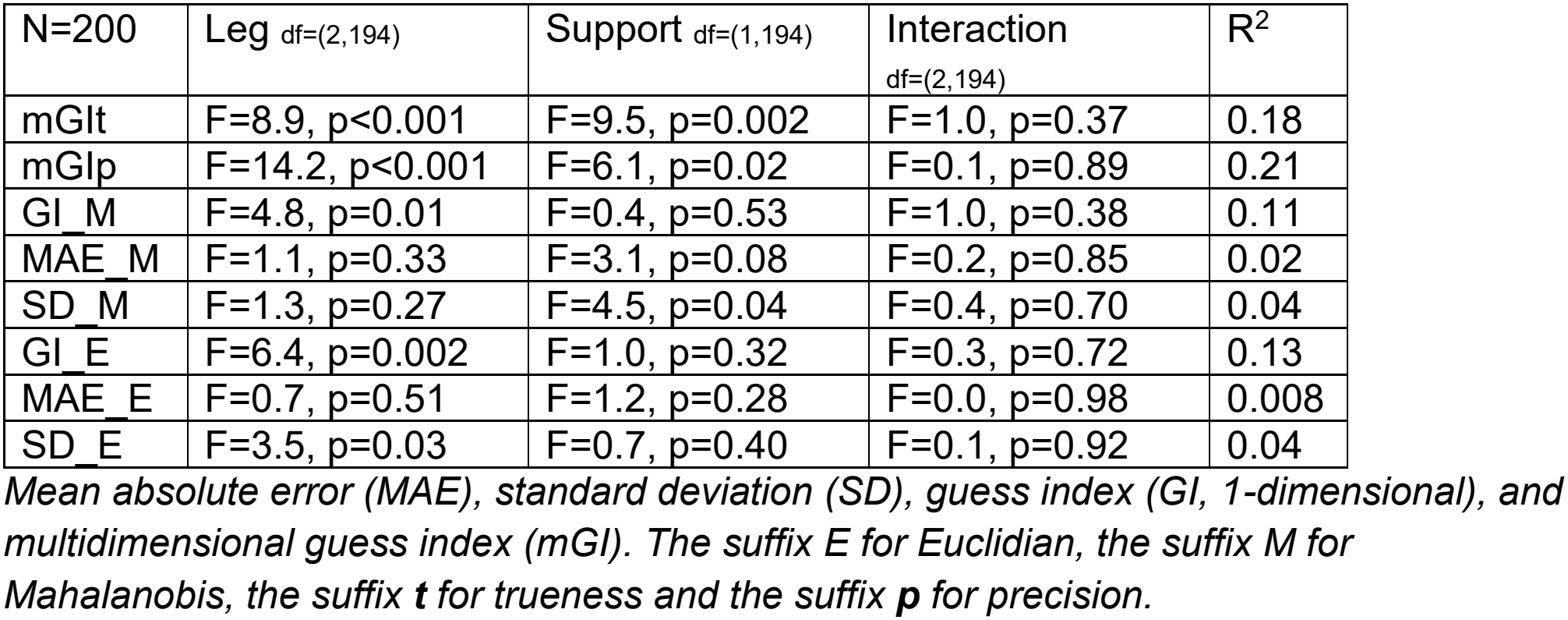
Results of the statistical models.

| N=200 | Leg df=(2,194) | Support df=(1,194) | Interaction df=(2,194) | R<sup>2</sup> |
|---|---|---|---|---|
| mGIt | F=8.9, p<0.001 | F=9.5, p=0.002 | F=1.0, p=0.37 | 0.18 |
| mGIp | F=14.2, p<0.001 | F=6.1, p=0.02 | F=0.1, p=0.89 | 0.21 |
| GI_M | F=4.8, p=0.01 | F=0.4, p=0.53 | F=1.0, p=0.38 | 0.11 |
| MAE_M | F=1.1, p=0.33 | F=3.1, p=0.08 | F=0.2, p=0.85 | 0.02 |
| SD_M | F=1.3, p=0.27 | F=4.5, p=0.04 | F=0.4, p=0.70 | 0.04 |
| GI_E | F=6.4, p=0.002 | F=1.0, p=0.32 | F=0.3, p=0.72 | 0.13 |
| MAE_E | F=0.7, p=0.51 | F=1.2, p=0.28 | F=0.0, p=0.98 | 0.008 |
| SD_E | F=3.5, p=0.03 | F=0.7, p=0.40 | F=0.1, p=0.92 | 0.04 |

*Mean absolute error (MAE), standard deviation (SD), guess index (GI, 1-dimensional), and multidimensional guess index (mGI). The suffix E for Euclidian, the suffix M for Mahalanobis, the suffix **t** for trueness and the suffix **p** for precision.*

#### Reaching

In a second motor study, the same populations were asked to reach toward five targets using either hand [17]. The task was primarily designed to characterize hand kinematics, with end-effector matching accuracy as a secondary objective. Therefore, task instructions did not emphasize end-effector accuracy. Nevertheless, the targets were defined in three-dimensional space, providing an example of extending the *mGI*s to higher-dimensional movement data.

As described above, the appropriate null agent depends on the capacity being assessed. In the stepping task, we evaluated the ability to modulate movement across target conditions and therefore used a stereotypical null agent. Under this model, a participant unable to execute a movement and therefore remaining at the starting position could receive the same score as a participant who executed the same stereotyped movement on every trial, even though their overall motor abilities differ. This is not a contradiction: both participants lack the specific capacity to modulate their movement according to the target. Distinguishing between these cases requires defining a different capacity and, consequently, a different null agent. To illustrate this principle, we defined the capacity of interest in the reaching task as movement generation and used a paralysis-based null agent that remained at the palm’s starting position on every trial. Its predicted error was defined as the vector from the starting position to the target.

First, we evaluated the magnitude and StD of the scores along each measurement dimension, and the correlations between the scores. In addition, we also evaluated the mean to StD ratio along each dimension. These are all summarized in Table 8.

**Table 8.** Parameters that compromise multidimensional aggregation-reaching.

|  | ***x*** | ***y*** | ***z*** | ***Pearson***<br>*[xy,xz,yz]* | ***µ/σ***<br>*[x,y,z]* |
|---|---|---|---|---|---|
| ***GI*** | 0.08 (0.11) | 0.13 (0.16) | 0.10 (0.18) | [0.8, 0.4,0.5] | [0.7,0.8,0.5] |
| ***MAE*** | 38.5 (21.0) | 40.0 (29.4) | 21.4 (23.2) | [0.6,0.4,0.7] | [1.8,1.4,0.9] |
| ***SD*** | 32.7 (18.8) | 32.2 (22.6) | 17.1 (18.2) | [0.5,0.5,0.7] | [1.7,1.4,0.9] |

*Mean absolute error (MAE), standard deviation (SD), guess index (1-D GI), and mean to standard deviation ratio (µ/σ). Pearson R is the correlation coefficient between scores along the x and y axes.*

Consistent with the previous results, in all cases, the magnitudes and/or StD differed between at least 2 out of the 3 test dimensions, and/or correlation between scores along at least 2 test dimensions was observed. The mean to StD ratio also differed between dimensions for all scales, with a minimal difference of 190% between 2 dimensions for all scales. Thus, analysis of this dataset also revealed vulnerabilities for the Euclidian- and Mahalanobis-based multidimensional aggregation approaches.

Next, we evaluated the correlation and agreement between ranks based on the *mGI* scales and ranks based on Euclidian and Mahalanobis distances. This analysis appear in Table 9 and Figure 5, showing that, despite of well correlated ranks, agreement between scales was rather poor in all cases.

**Figure 5.**
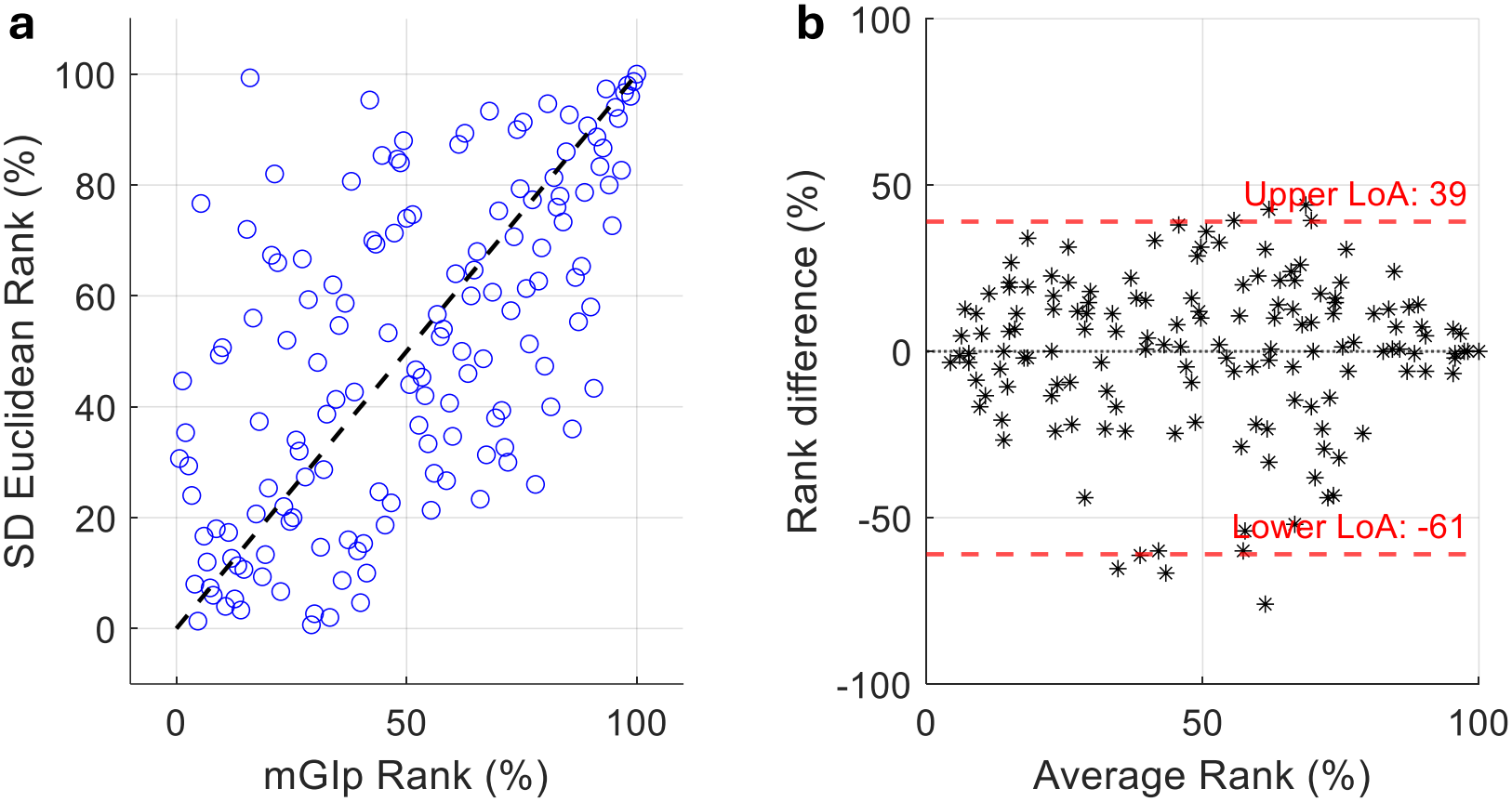
Agreement between rankings obtained with mGIp and SD_E in the reaching dataset. Left: percentile rank based on SD_E plotted against percentile rank based on mGIp. The diagonal identity line represents identical rankings. Right: difference between the two percentile ranks plotted against their average rank (Bland-Altman analysis). Dashed horizontal lines indicate the empirical 2.5th and 97.5th percentiles of the rank differences.

**Table 9.**
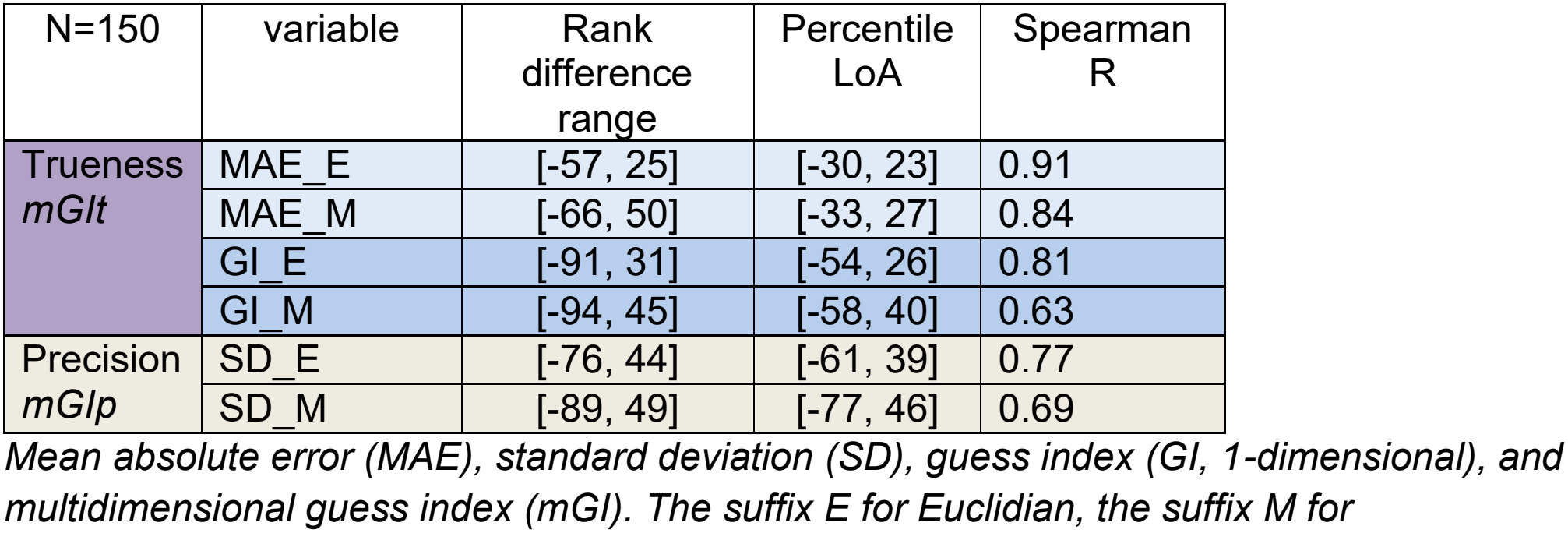
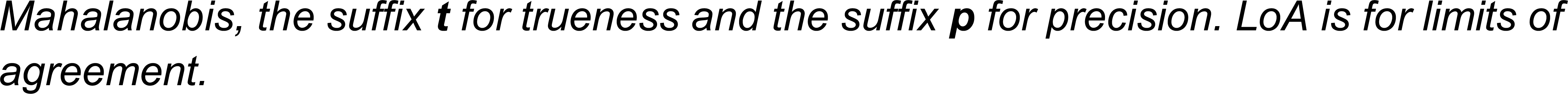
Correlation and agreement-reaching.

Given that this task was not designed to capture differences in end-effector matching errors, we refrained from comparing factors.

## Discussion

The main takeaway from this report is that performance in a task is better interpreted as its deviation from the performance predicted for a null agent, because this formulation accounts for distortions introduced by conventional performance scales when behavior is optimized and when task performance does not directly reflect the tested function. In this report, we generalize this framework and extend the original proprioceptive null agent to an agent with zero capacity for the specific function of interest. Using this framework, we show that performance errors are sensitive to factors unrelated to the tested function, regardless of the number of dimensions examined. We also confirm that the hypothetical geometric and statistical features known to compromise multidimensional aggregation were present in all investigated datasets, and that the *mGI*s fundamentally quantify different constructs from conventional performance scales. In some cases, the *mGI*s also showed better discrimination of experimental factors.

### The zero-capacity null agent

The motivation for developing the SSP framework and the original GI was to better quantify proprioceptive acuity and support deficit detection in clinical populations. The SSP was originally introduced as a special case of an ideal observer whose perceived reliability of task-relevant sensory input was zero and who therefore relied exclusively on prior information to perform optimally under the task’s decision rule. The agent presented here is a more general form of the SSP. Like the SSP, it has zero capacity for a specific function required to succeed in the task. Based on the information and abilities available to the agent, its best possible performance under the task rules and loss function can be predicted. In this generalized form, the agent is not tied to a particular reporting strategy, and the task is not limited to one-dimensional sensory position matching. In some cases, a prior distribution and strategic reporting are meaningful; in others, they are redundant, and the null prediction must be formulated differently to represent the best performance achievable by an agent lacking the targeted function. The theoretical role of the null agent is therefore twofold: to expose limitations of conventional performance metrics and to provide an explicit performance benchmark.

In a previous report [3], we applied this logic to a one-dimensional task and showed how test structure and prior information affect performance. Here, we applied the same principle to multidimensional tasks and showed that multidimensional errors are sensitive to similar factors. This sensitivity can cause scores based on summary statistics to conflate variance related to the tested function with variance introduced by the task, thereby obscuring the level of the function under investigation and limiting deficit detection.

This problem can be addressed by defining performance as the divergence between observed performance and the performance predicted for a null agent. The null agent is a flexible, function-specific construct that can be defined in different ways, and multiple null agents can be used within the same task. When the null agent is formulated as an optimal agent, its predicted performance depends on the loss function used to define optimality; here, the sensory null agent was defined as an optimal agent minimizing squared error. In contrast, the motor null agents were fixed-response agents that produce the same response on every trial: one represented an agent unable to modulate movement, whereas the other represented an agent unable to move. Either motor null agent could have been applied to either motor task, as could other null agents. The appropriate choice therefore depends on the specific research question and on how the task is formulated. Other loss functions could be used when an optimal null agent is appropriate and justified by the task and the function of interest.

The idea that strategic responding by an agent lacking task-relevant information can determine performance is well established in psychophysics [5]. This logic can be applied beyond probabilistic forced-choice tasks, including non-probabilistic methods such as the method of adjustment [5], and potentially to many other behavioral domains. In such cases, divergence from the benchmark can be used as a performance scale, rather than setting a threshold for true discrimination, as is commonly done in probabilistic tasks. The position-matching tasks used here illustrate the framework but do not represent an exhaustive set of possible applications.

Finally, different priors and test structures affect the error patterns of a null agent. Within a single study, these effects can sometimes be reduced by using a fixed test structure and a precision-based outcome that is insensitive to the prior. However, this approach excludes trueness-related information and can complicate comparisons across studies with different target structures. Moreover, using a robotic apparatus to present targets does not guarantee that the effective target distribution is identical across participants. Target positions are usually reproduced in the device’s coordinate frame rather than in a participant-specific body-centered frame; differences in posture, limb geometry, or workspace alignment can therefore alter the target distribution experienced by each participant.

Moreover, if precision is computed separately for each target position, a null agent that reports the same value on every trial will have zero or near-zero error variance. Because low error variance is usually interpreted as good performance, the null agent can paradoxically appear to perform well. This effect is not limited to hypothetical null agents. In proprioceptive assessment, for example, a larger sensory deficit may increase reliance on prior information and thereby reduce error variance. Unless target variability is explicitly considered, this reduced variance cannot be distinguished from the reduced variance of a high-performing participant. This prediction cautions against computing precision separately around individual targets unless the paradoxical effect is explicitly controlled.

### Multidimensional aggregation and the mGIs

Generalizing the one-dimensional solution to multidimensional tasks was not straightforward. When the goal is deficit detection, Euclidean aggregation of dimension-specific scores followed by comparison with a reference distribution may appear straightforward, but it has clear limitations. It requires comparable magnitudes and variances across dimensions and assumes limited interdependence among them (see Supplementary Materials). We expected these assumptions to be violated in real data [11, 18], and this was indeed the case across the datasets examined.

Several factors can produce differences in magnitude across dimensions, including coordinate transformations and biomechanics [19, 20], the relative importance of performance along each dimension and differences in task difficulty, and the choice of coordinate frame. In the contralateral position-matching task, for example, matching along one dimension is direct, whereas matching along the other is effectively mirror matching. This difference does not mean that either dimension is more important or better reflects proprioceptive acuity. Also, throughout this manuscript, we used Cartesian coordinate frames, although there is no reason to assume that this frame is more meaningful than any other representation. For example, a polar coordinate frame may be more appropriate in some tasks [21], including sensory tasks [11]. In such a frame, differences in magnitude and variability are almost inevitable because the dimensions are measured in different units, such as distance and angle.

Correlations among dimension-specific scores were also expected because the tested function was defined globally. In the sensory domain, coordinate transformations can induce dependencies among dimension-specific scores [19, 20], and a deficit in the tested function (in position sense) may manifest across tested dimensions, even if not to the same extent. This assumption is reasonable within the same sensory submodality, although not necessarily across different proprioceptive submodalities [22]. Low correlations across submodalities may therefore reflect limited generalization of deficits or measurement noise in conventional scales, as observed in the datasets examined here. Applying the proposed framework across proprioceptive submodalities may help clarify this issue.

Using a group-level Mahalanobis distance instead of Euclidean distance addresses differences in measurement units, and therefore in the magnitudes and variances of dimension-specific scores, as well as differences in covariance structure. [12]. However, Mahalanobis distance is inherently direction-insensitive, whereas GI-type and summary-statistics-based scales are directional: smaller values indicate less error and better performance, whereas larger values indicate more error and worse performance. We therefore considered an uncentered Mahalanobis-like distance. This approach is expected to be appropriate when the ratios of the mean to the standard deviation (*μ*/*σ*) are comparable across dimensions, although it remains unclear how large a difference between these ratios must be to compromise the score. This condition was not met in any of the datasets examined, making the relative influence of individual dimensions on the aggregated score difficult to anticipate or control.

Given these considerations, aggregation in error space, rather than in score space, may be more appropriate. Error space is non-directional in the sense that equally large positive and negative deviations have the same meaning: they are equally bad. Centering the errors therefore does not remove meaningful directional information and is appropriate when estimating *precision*. An uncentered version is also reasonable because: (1) the mean error is expected to be small relative to the overall error magnitude, since positive and negative errors tend to cancel when averaged; and (2) the same mean enters both the numerator and denominator (in the m*GI*). Both properties help reduce the effect of possible scale differences across dimensions on the aggregated score (see Theoretical Framework and Supplementary Materials). We therefore embedded the Mahalanobis distance into the *GI* formulation, preserving the *GI*’s control over differences in priors and target distributions, as well as its interpretable anchor. This formulation also controls for the covariance structure of the errors, which is closely related to the prior and target distributions.

A critical aspect of the *mGI* formulations is the choice of covariance matrix. The same covariance matrix must be used for observed and null-predicted errors so that both are evaluated in the same multidimensional geometry. During the development process, we considered covariance matrices derived from observed errors, null-predicted errors, or a combination of both. These choices correspond to different interpretations of the metric. A covariance matrix derived from null-predicted errors defines the geometry primarily from the task structure. For the basic position-matching SSP, for example, the covariance of predicted errors is closely related to the covariance of the tested target positions. This approach captures task geometry but does not use the participant’s own trial-to-trial variability or cross-dimensional correlations. A covariance matrix combining observed and predicted errors provides a more symmetric construction, but makes the weighting structure depend simultaneously on the participant’s performance and the null prediction, reducing interpretive transparency. In the present implementation, we used the covariance matrix of the participant’s observed errors. Thus, the participant’s own multidimensional error structure defines the common geometry in which observed and null-predicted errors are evaluated. This choice is consistent with the intended individual-level formulation of the *mGI*s.

An alternative implementation (see Supplementary Materials) could retain the observed-versus-predicted comparison while using a covariance matrix estimated from a reference group or cohort. This approach would define a common population-level geometry for the errors and may be preferable in some settings. However, it would not adapt the geometry to each participant’s empirical error structure. The distinction is analogous to that between a group-level mean and a participant-specific prior: a group-level geometry may be appropriate for normative comparison, but may not account for a participant’s error structure. The choice of covariance definition is therefore part of the score’s definition and should be justified by the research question. Systematic evaluation of alternative covariance definitions is an important direction for future research.

When applying the *mGI*s, we observed slightly better discrimination of age-group and target-hand effects in the sensory dataset than with the alternative scales. The effect was small, likely reflecting the modest effect sizes of these factors. A stronger improvement was observed in the stepping dataset, where the *mGI*s were the only scales that discriminated both leg and support effects, and *mGIp* was the only scale that differentiated paretic from nonparetic legs. These discriminations were clinically plausible and consistent with the intended null model. Nevertheless, stronger discrimination in these datasets does not establish that the *mGI*s are universally superior or clinically valid. It shows that, under the selected null models and covariance geometry, the *mGI*s aligned more closely with the factors examined in these datasets.

The most striking difference among scales occurred at the individual level. Specifically, participant rankings differed substantially across scales. Rank differences spanned many percentile points on average and, for some individuals, approached the full rank range. Correlation and agreement are often evaluated together in method-comparison studies [16]. Here, their combination shows that *mGI*s and conventional scales quantify related but distinct constructs. Put simply, different scales measure different properties. Conventional scales are relatively fixed summaries of task performance in terms of *trueness* or *precision*, even when performance does not exclusively reflect the function under investigation. In contrast, *mGI* scores quantify the divergence between observed performance and the performance predicted by a specified function-specific null model. The present findings therefore do not establish or refute the clinical validity of the *mGI*s. Validity requires independent study designs, external criteria, reliability testing, and prospective evaluation. Rather, the findings illustrate that the choice of scale can alter the apparent relative standing of individual observations and the apparent sensitivity to experimental or clinical factors. The appropriate scale therefore depends on the function or research question of interest.

Finally, ISO 5725-1:2023 uses *accuracy* as a general term encompassing trueness and precision, that cannot be reduced to a single measure without losing meaning. In the present manuscript, *mGI* scores do not directly measure either trueness or precision; rather, they quantify divergence from a null-agent prediction in terms of one of these properties. Because both forms ultimately express divergence from the same functional benchmark, they could in principle be combined into a single accuracy-related score. This is primarily a conceptual issue, and we leave the development and evaluation of such a combined measure to future work.

## Conclusions

Performance is not identical to function. A function-specific null agent provides an explicit benchmark: the best performance achievable by an agent with zero capacity for the particular function under investigation. The *mGI*s are one multidimensional implementation of this principle, not a unique solution. Their value lies in making the benchmark and geometry explicit while allowing alternative formulations when the scientific question demands them.

Future work should evaluate the clinimetric properties of the *mGI*s and of alternative formulations based on the same principle, including test–retest reliability, sensitivity to trial number, covariance estimation, coordinate representation, loss function, and null-agent specification. Studies should also apply these principles to other data types, such as movement kinematics, and test whether null-agent scores improve prediction, diagnosis, or sensitivity to change beyond conventional performance measures.

## Methods

### Tasks

#### Sensory position-matching

For sensory position-matching, we used data reported previously [7, 13-15], provided by the KU Leuven group. Briefly, younger and older adults, all right-handed, performed a contralateral mirror-matching task. The arm to be assessed was passively moved by a robot to one of several target positions on a horizontal plane in front of the participant and lateralized to the tested hand. Participants were instructed to actively mirror-match that position with the other hand on the plane in front of the matching hand and to verbally report when they reached their intended position. Each target position was presented six times in random order. In all cases, the right hand served as the target hand; in a subset of participants, both hands served as targets. For a more detailed description, see the original reports.

#### Motor position-matching

For motor position-matching, we used data from two ongoing studies (unpublished), provided by the Ben-Gurion group. Both studies were approved in advance by the local ethics committee at the Adi-Negev Nahalat-Eran Medical Center (ADINEGEV-2023_106), and written informed consent was obtained from all participants prior to enrollment.

In the stepping position-matching task, participants included healthy controls and persons with stroke (PwS). Participants first walked along a 10 m course to determine their mean stride length. They then stood in front of one of three stepping targets: (1) directly in front of the stepping leg at a distance equal to the mean stride length; (2) directly in front of the stepping leg at a distance 15% greater than the mean stride length; and (3) at a distance equal to the mean stride length but translated 15% medially relative to the stepping leg. Participants were instructed to make two steps (one stride) and to step as precisely as possible onto the target with the center of their forefoot. Both legs were tested under two support conditions: (1) holding onto handrails located at their sides and (2) without using this support. Each target position was presented five times in random order.

In the reaching position-matching task, the same two populations were tested. Participants were instructed to reach for one of five possible target positions on a height-adjustable table in front of them, differing in their three-dimensional coordinates. Participants performed the task with both hands, but no specific instructions were given regarding endpoint precision, as this study was designed to capture movement kinematics, with end-effector accuracy being a secondary objective. Each target position was presented eight times for the paretic arm and three times for the nonparetic arm, in random order.

### Data analysis

In all cases, raw data processing and computations were conducted in MATLAB (2022a, Natick, MA). Dedicated scripts were used to extract the coordinates of each target and reported position on each trial. Trials belonging to the same experimental block (i.e., a unique set of experimental conditions, such as left or right hand) were analyzed independently. Specifically, the MAE, SD, and GI were computed for each dimension, and Euclidean and Mahalanobis distances were computed based on these values. The *mGI*s were also computed for each block independently. For both the group-level Mahalanobis distance and the *mGI*s, the inverse of the covariance matrix was computed using Cholesky decomposition, which offers excellent numerical stability and is natively implemented in MATLAB.

To facilitate translation to clinical settings, we included the covariance matrices (based on younger controls only) used to compute the Mahalanobis distances in the sensory dataset, and provide the value of the 95^th^ percentile along all scales (among the control group), which can be used for deficit detection. These are provided in the Supplementary Materials, Table S1.

### Statistical analysis

Statistical analyses were performed in SPSS (version 31.0, IBM Corp., Armonk, NY). Comparisons between factors were conducted using linear models or mixed-effects models when repeated measurements were present. All outcome measures were natural log-transformed prior to statistical analysis to address right-skewed distributions. In all cases, model residuals were inspected for distributional assumptions, and the significance level was set a priori at α < 0.05. As a measure of effect-size, we use the R^2^ or pseudo-R^2^, depending on the model.

## Statements

### Data Availability

No original data was generated in this study.

### Ethics

This study did not involve the recruitment or testing of new human participants. The providers of all original datasets confirmed that the original studies received approval from the relevant ethics committee and that written informed consent was obtained from all participants prior to their enrollment.

### Declaration of AI use

During the preparation of this manuscript, the authors used LLM to improve language, grammar and overall readability. After using this tool, the authors reviewed and revised the content as needed.

## Footnotes

1 Rank differences were calculated by subtracting each participant’s rank on the alternative scale from their rank on the *mGI* scale: 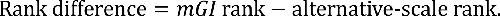 Positive values indicate a higher (worse) ranking based on the *mGI* than on the alternative scale, whereas negative values indicate a lower (better) ranking based on the *mGI*.

