## Supplementary Materials for "Performance is not function: Quantifying functional capacity as divergence from an optimal null agent"

### Formal proof of the optimal behavior in a position matching task

Let $X$ denote a random guess of a target random variable $Y$, and assume that $X$ and $Y$ are uncorrelated.

The expected squared error of the guess is

$$E[(X - Y)^2].$$

Using the identity

$$E[Z^2] = Var(Z) + (E[Z])^2.$$

For

$$Z = X - Y,$$

we obtain

$$E[|X - Y|^2] = Var(X - Y) + E[X - Y]^2$$

$$= Var(X) + Var(Y) - 2Cov(X, Y) + |E[X] - E[Y]|^2$$

Since $X$ and $Y$ are uncorrelated,

$$Cov(X, Y) = 0,$$

$$E[|X - Y|^2] = Var(X) + Var(Y) + |E[X] - E[Y]|^2$$

Thus, the expected squared error is determined by the sum of three positive terms: the variance of the guess, the variance of the target, and the squared difference between their means. Because $Y$ is fixed and $X$ is under our control, we can minimize the terms that depend on $X$.

First, by choosing a constant $X = C$,

$$Var(X) = 0$$

and

$$E[X] = C.$$

To minimize the second term that depends on $X$, we can choose the constant guess $C$ to be equal to $E[Y]$, namely,

$$X = E[Y].$$

Therefore, among all constant guesses, the optimal strategy under squared-error loss is always to report the mean of the target distribution.

However, this value might be unknown to the SSP, forcing it to rely on his prior distribution. This makes no difference, because the solution is true if the distribution of $Y$ represent the true distribution of targets, or that of the SSP’s prior beliefs about this distribution.

In other words, without any information about the target location, the optimal constant prediction under squared-error loss is the mean of the target positions. If the mean of the targets’ distribution is unknown, the observer can instead rely on their prior distribution. The optimal constant prediction is then the mean of this prior distribution.

Finally, in position-matching tasks the distribution of $Y$ is determined a-priori by the experimenter. Since the variance of $Y$ directly affects the expected squared error, under the same optimal strategy, different distributions of $Y$ would yield different outcomes.

### Aggregation across multiple dimensions

The original Sensible Senseless Person (SSP) model [1] was used to critically evaluate common outcome measures used to quantify performance in the joint-angle position-matching task. It was then used to derive an alternative scale that accounts for prior-driven strategic reporting: the Guess Index (GI). The GI expresses an individual’s performance relative to the performance predicted for an SSP under the same target structure and prior.

Specifically:

$$GI = \frac{\sum (r_i - t_i)^2}{\sum (\mu - t_i)^2}$$

Where $r_i$ and $t_i$ are the reported and tested values in the $i$-th trial, and $\mu$ is the mean of the prior distribution (estimated from all reports).

A direct extension of this one-dimensional solution to two dimensions is a geometric combination of the dimension-specific GI scores:

$$GI\_E = \sqrt{GI_X^2 + GI_y^2}$$

When the objective is to identify extreme values that may indicate proprioceptive deficits, a GI_E threshold corresponding to the 95th percentile of a reference population can be used. However, a problem arises when the magnitudes or variances of GI scores differ substantially across dimensions. In that case, GI_E is dominated by the dimension with larger values, and extreme values along the other dimension or dimensions may be underrepresented (Figure S1A). Because deficit detection relies on identifying extreme values, this possibility must be accounted for or controlled.

### Why scaling dimensions is not sufficient

One possible solution is to evaluate each dimension separately and express GI relative to the reference population’s distribution. For a two-dimensional test, this yields two values per participant; tests spanning more dimensions yield correspondingly more values, making the resulting profile increasingly cumbersome and potentially difficult to interpret. A more parsimonious solution is to scale each dimension to the reference population’s distribution (for example, by converting GI scores to z-scores) before computing a distance score. This preserves a scalar representation of performance and facilitates interpretation.

Neither evaluating each dimension separately nor scaling alone is sufficient when GI values are correlated across dimensions. In that case, a participant may appear normal on each dimension separately, and their Euclidean distance score may also appear normal, yet still be unusual with respect to the joint distribution (Figure S1B). Addressing both problems requires scaling and accounting for the covariance structure of the reference distribution. A suitable multidimensional measure should therefore account for both differences in scale and correlations among dimensions.

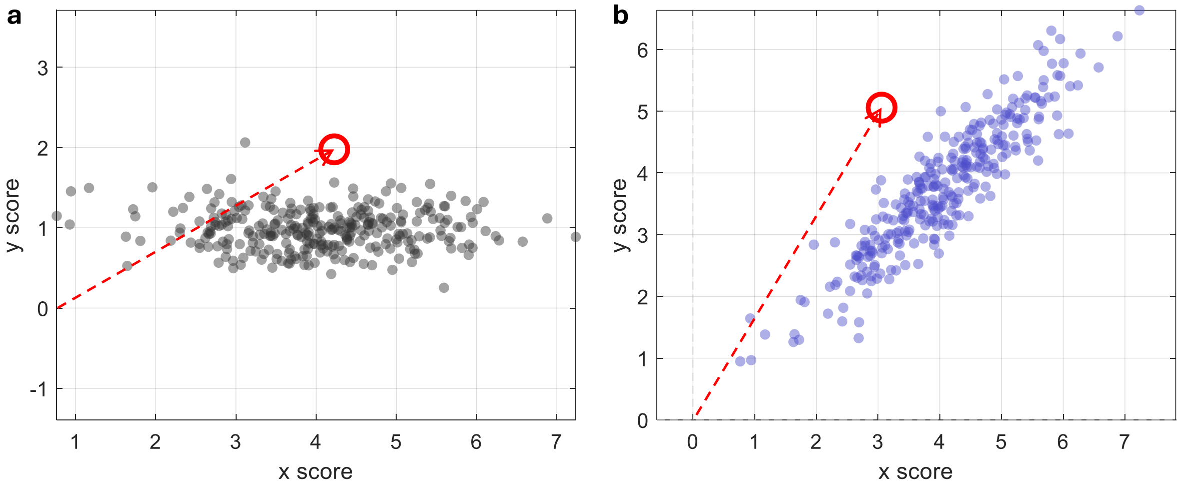


*Figure S1. In panel **a**, simulated group level data where magnitude and variance of the score (GI or other) along one dimension is much greater than along the other. In panel **b**, magnitudes and variance are the same across dimensions, but values are correlated. In both cases, the unusual participant (red empty dot) will not be detected based on his distance score (red arrow), although he clearly deviates from the population’s distribution, possibly indicating sensory deficit.*

### Population-based Mahalanobis distance and its limitations

#### Mahalanobis distance:

Mahalanobis distance [2] is widely used to quantify the standardized distance of an observation from the center of a multidimensional distribution. It accounts for differences in scale and covariance by decorrelating the measurement dimensions and expressing each dimension in standardized units. The Mahalanobis distance is therefore suitable for identifying multivariate outliers while accounting for differences in scale and covariance across dimensions. It is computed as:

$$d_m = \sqrt{(x - \mu)^T \Sigma^{-1} (x - \mu)}$$

Where $d_m$ is the Mahalanobis distance, $x$ is the score (*GI* score) vector across all dimensions, and $\mu$ and $\Sigma$ are the mean and covariance matrix computed from the reference population.

One limitation, however, is that Mahalanobis distance quantifies how far an observation lies from the center of the reference distribution. Consequently, it identifies observations that are atypical relative to the reference distribution but does not distinguish whether the deviation represents unusually good or unusually poor performance. It therefore does not account for the directionality of GI-type scores (Figure S2).

### Uncentered Mahalanobis distance:

One possible solution is to omit the subtraction of the reference mean, $\mu$, so that the distance is computed from zero rather than from the center of the reference distribution. Although this approach addresses directionality relative to zero, it reintroduces sensitivity to differences in magnitude across dimensions. Moreover, incorporating differences in magnitude into a metric that already depends on variances and correlations may produce interactions that are difficult to anticipate, interpret, and control.

One possible approach is to standardize the scores before computing the distance, for example by calculating uncentered z-scores for each dimension. Although this transformation equalizes variances across dimensions, it does not ensure that the distributions are similarly displaced from zero. Specifically, the center of each standardized distribution is displaced from zero by $\mu/\sigma$, the ratio of its mean to its standard deviation. Because there is no reason to assume that this ratio is similar across dimensions, differences in displacement from zero remain unresolved. Consequently, a dimension whose distributional center lies farther from zero, expressed in units of its standard deviation, may exert a disproportionate influence on the resulting distance score.

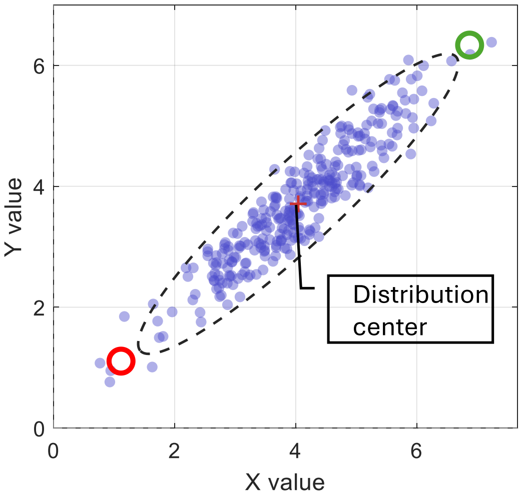


*Figure S2**.** Two-dimensional distribution of scores bounded by a 95% confidence ellipse (dashed line). Mahalanobis distance quantifies a point's standardized distance from the distribution center. Because both red and green markers lie outside the ellipse, both are extreme relative to the center and share an equal distance score. However, red denotes a "good" extreme and green a "bad" extreme based on distance from 0 (perfect performance). *For clarity, values are shown prior to centering and decorrelation.*

#### *Moving from GI score space to error space*

As shown above, applying Euclidean or Mahalanobis distance to GI scores, or to scores from any other scale, across dimensions presents several challenges when the resulting values are evaluated relative to a reference distribution. We therefore considered aggregating trial-level error vectors rather than dimension-specific scores.

Specifically:

$$mGI = \sqrt{\frac{\sum_{i=1}^{n} {\rho_i}^T \rho_i}{\sum_{i=1}^{n} {\psi_i}^T \psi_i}}$$

Where $\rho_i$ and $\psi_i$ denote the observed (real) and predicted multidimensional error vectors on the i*th* trial, respectively. This Euclidean-based solution remains sensitive to the factors described above, which affect the relative weight assigned to each error. For example, an error along a dimension with high error variance should not receive the same weight as an error of the same magnitude along a dimension with low error variance. Similarly, an error that is far from the center of a multidimensional distribution should be weighted more heavily, even when its distance from the center of each individual dimension is modest, as can occur when errors are correlated across dimensions.

Furthermore, unlike GI scores, which are unitless ratios, spatial errors are expressed in physical units. Although most researchers use a Cartesian coordinate frame, possibly for convenience, there is no reason to assume that the central nervous system represents movement in this frame (see [5]). Computational models support the possibility that movement may be represented in a polar coordinate frame, in which the two dimensions are measured in different units: distance and angle [6]. In such a frame, differences in error magnitude and variance across dimensions are almost inevitable, and their aggregation might be meaningless.

### The multidimensional Guess Index (mGI)

As discussed above, Mahalanobis distance addresses scale, variance and covariance by expressing deviations in standardized units and incorporating the covariance structure of the measured dimensions. Furthermore, error dispersion is a measure of *precision*, so centering errors is not a problem. We therefore integrate a Mahalanobis-type quadratic form directly into the GI framework.

Specifically:

$$mGIp = \sqrt{\frac{\sum_{i=1}^{n}(\rho_i - \bar{\rho})^T \Sigma^{-1}(\rho_i - \bar{\rho})}{\sum_{i=1}^{n}(\psi_i - \bar{\psi})^T \Sigma^{-1}(\psi_i - \bar{\psi})}}$$

Where, $\rho_i$ and $\psi_i$ denote the observed (real) and predicted error vectors, respectively, on trial $i$; $\bar{\rho}$ and $\bar{\psi}$ denote their respective mean vectors; and $\Sigma$ denotes the error covariance matrix. Expressed as a ratio of Mahalanobis distances, the *mGIp* accounts for anisotropic error variance and correlations across dimensions. At the same time, it preserves the intuitive interpretation and anchor value of the original one-dimensional index. This formulation is closely related to *precision* because it compares the dispersion of observed and null-predicted multidimensional errors.

Because the prior is estimated from the mean of all reported values, $\bar{\rho} = \bar{\psi}$, and the shared mean represents the systematic bias (i.e., the mean signed error). This bias is expected to be small relative to the overall magnitude of the errors, as positive and negative errors tend to cancel when averaged. Furthermore, because the same directional bias contributes to both the numerator and denominator, taking their ratio can reduce the influence of disproportionate dimensional contributions. Thus, a trueness-related variant, in which the mean error vector is not subtracted, is also reasonable.

This latter variant is consistent with the one-dimensional GI formulation.

Specifically:

$$mGIt = \sqrt{\frac{\sum_{i=1}^{n} {\rho_i}^T \Sigma^{-1} \rho_i}{\sum_{i=1}^{n} {\psi_i}^T \Sigma^{-1} \psi_i}}$$

The above formulation is not restricted to two dimensions and can be extended to any number of dimensions. Importantly, in one dimension the covariance matrix reduces to a scalar error variance. Because the same variance enters the numerator and denominator, it cancels from the ratio; this simplification does not generally occur in higher dimensions. Consequently, in one dimension:

$$mGIt = \sqrt{\frac{\sum_{i=1}^{n} {\rho_i}^T \rho_i}{\sum_{i=1}^{n} {\psi_i}^T \psi_i}} = \sqrt{GI}$$

That is, in 1D, *mGIt* is reduced to the square root of the *GI*.

### A group-level mGI and the role of the covariance structure

The above formulations control for three participant-specific factors: the prior distribution, the target distribution, and the covariance structure of the errors. The latter is closely related to the first two because it partially reflects the relationship between the spatial distribution of targets and the prior. Thus, none of these factors is expected to affect an individual’s *mGI* score.

One might instead consider the participant-specific covariance structure as containing important information that should be evaluated. In that case, an individual’s errors could be evaluated relative to the covariance structure of errors in a reference population or reference condition. For example, when patients are compared with a reference population, the mean vector and covariance matrix of multidimensional errors can be estimated from the reference population. The error vectors of both patients and controls can then be evaluated using this common geometry. In this case, the participant-level prior and target distribution are still under control (they do not affect the final score), and the participant-level covariance structure is evaluated against that of the reference group.

Group-level and participant-level covariance structures are not the only possible choices. The covariance matrix can also be estimated in different ways, each corresponding to a different research question. For example, one could use the covariance of observed errors, the covariance of null-predicted errors, or a covariance matrix that incorporates both. The consequences of these choices are important and should be systematically evaluated in future work, but are beyond the scope of the present report.

Table S1: covariance matrices and cutoff values for the sensory test

| Variable | Covariance matrix of controls | Value of the $95^{th}$ percentile | | |
| --- | --- | --- | --- | --- |
| | | Mahalanobis | Euclidian | *mGI*s |
| GI_M | [0.0947, 0.0041; 0.0041, 0.0034] | 3.61 | 0.69 | |
| MAE_M | [$5.71 \times 10^{-4}$, $2.15 \times 10^{-5}$; $2.15 \times 10^{-5}$,$5.992 \times 10^{-5}$] | 5.21 | 0.09 | |
| SD_M | [$2.88 \times 10^{-4}$, $4.29 \times 10^{-5}$; $4.29 \times 10^{-5}$, $2.71 \times 10^{-5}$] | 5.44 | 0.06 | |
| *mGIt* | | | | 0.52 |
| *mGIp* | | | | 0.35 |

*Mean absolute error (MAE), standard deviation (SD), guess index (GI, 1-dimensional), and multidimensional guess index (mGI). The suffix **E** for Euclidian, the suffix **M** for Mahalanobis, the suffix **t** for trueness and the suffix **p** for precision.*
